# CD38 redistribution protects natural killer cell from daratumumab-induced fratricide while enhancing anti-myeloma activity

**DOI:** 10.64898/2026.12.08.772200

**Authors:** Seung Hee Choi, Hail Park, Ki Seo Ryu, Minwook Lee, Eunchong Maeng, Eun-Su Ko, Seohyun Cho, Isaac Kim, So-Young Rah, Kyung-Soon Park

## Abstract

Daratumumab (DARA), an anti-CD38 monoclonal antibody, has substantially improved the treatment of multiple myeloma (MM), yet its therapeutic efficacy can be compromised by the depletion of CD38-expressing natural killer (NK) cells through antibody-induced fratricide. Protecting NK cells from DARA-mediated elimination while preserving their antitumor function remains an important challenge. Here, we demonstrate that chemical priming of NK cells with 25 kDa branched polyethylenimine (25KbPEI) promotes intracellular redistribution of CD38, reducing its surface accessibility to DARA and attenuating NK cell fratricide while enhancing cytotoxic function. In an MM xenograft model, chemically primed primary human NK cells combined with DARA improved tumor control and prolonged survival compared with either treatment alone. Mechanistically, chemical priming increased intracellular ADP-ribose (ADPR) levels and activated CD38-associated, TRPM2-dependent Ca²⁺ signaling. Genetic ablation of CD38 or TRPM2 abolished the priming-induced enhancement of perforin accumulation and cytotoxicity, establishing their functional requirement for chemical priming of NK cells. Furthermore, Ca²⁺-dependent signaling was associated with AMPK activation and lytic granule convergence, consistent with the establishment of a pre-armed cytotoxic state.

Together, these findings reveal that CD38 redistribution enables the functional decoupling of surface CD38 accessibility from CD38-associated signaling, thereby reducing susceptibility to DARA-induced fratricide while preserving the capacity for enhanced NK cell activation. This non-genetic strategy offers a potential approach to improving NK cell-based immunotherapy in combination with DARA.

## Introduction

Daratumumab (DARA), a human IgG1 monoclonal antibody targeting CD38, has substantially improved clinical outcomes in patients with relapsed and refractory multiple myeloma (MM) and has become an integral component of contemporary treatment regimens ^1^. Among its multiple mechanisms of action, antibody-dependent cellular cytotoxicity (ADCC), mediated primarily by natural killer (NK) cells, contributes to the elimination of CD38-expressing myeloma cells ^2, 3^. Paradoxically, however, DARA also targets CD38-expressing NK cells, leading to their rapid depletion through antibody-induced fratricide ^4, 5^. This unintended elimination of NK cells is particularly consequential because CD38 expression is associated with NK cell activation and cytotoxic competence ^6–9^. Thus, DARA therapy can simultaneously engage and deplete a key effector population responsible for its antitumor activity. Although the clinical contribution of NK cell fratricide to treatment resistance remains incompletely defined, preserving functional NK cells during DARA therapy represents an important opportunity to improve antibody-based immunotherapy.

To address this limitation, genetic deletion of CD38 has emerged as a strategy to generate NK cells resistant to DARA-induced fratricide. CD38-deficient NK cells exhibit resistance to DARA-mediated elimination, improved persistence, and enhanced antibody-dependent cytotoxicity against MM cells ^10^. However, CD38 is more than a therapeutic surface antigen; it is a multifunctional ectoenzyme involved in NAD^+^ metabolism and intracellular Ca^2+^ signaling ^11^. Through the generation of ADP-ribose (ADPR), CD38 can functionally engage the Ca^2+^-permeable channel TRPM2, a signaling pathway implicated in NK cell activation, cytotoxic granule trafficking, and target-cell killing ^7^. These observations raise an important consideration for CD38-directed NK cell engineering.

Although CD38 deletion can enhance NK cell resistance to DARA, it also removes CD38-associated signaling functions that may contribute to NK cell activation in specific contexts. An alternative strategy that reduces the surface accessibility of CD38 without eliminating the protein itself could therefore offer a means to protect NK cells from fratricide while preserving their capacity for functional activation.

The subcellular localization of CD38 may provide an opportunity to achieve these seemingly opposing objectives. Although CD38 is predominantly recognized as a cell-surface ectoenzyme, it can undergo endocytosis and traffic to intracellular compartments, where its localization may influence compartment-specific signaling ^12^. In principle, redistribution of CD38 away from the plasma membrane could reduce DARA binding without requiring permanent genetic disruption of CD38 expression. Whether such redistribution can simultaneously support intracellular signaling and enhance NK cell effector function, however, remains unclear. We previously developed a non-genetic chemical priming approach using 25 kDa branched polyethylenimine (25KbPEI), which markedly enhanced NK cell cytotoxicity through TRPM2-dependent Ca^2+^ signaling ^13^. This priming strategy increased the cytolytic readiness of NK cells without genetic modification, but the upstream molecular events responsible for TRPM2 activation were not established. These findings prompted us to investigate whether chemical priming alters CD38 localization and whether such changes could be exploited to improve the therapeutic efficacy of NK cells in combination with DARA.

Here, we demonstrate that 25KbPEI-mediated chemical priming induces CD38 redistribution, reducing DARA binding and NK cell fratricide. When combined with DARA, chemically primed NK cells exhibit enhanced anti-myeloma efficacy *in vivo*. Mechanistically, chemical priming increases intracellular ADPR levels and engages CD38-associated, TRPM2-dependent Ca^2+^ signaling, accompanied by AMPK phosphorylation, perforin accumulation, and lytic granule convergence. Together, our findings identify CD38 redistribution as a non-genetic strategy that protects NK cells from DARA-induced fratricide while enhancing their antitumor function, providing a potential approach to improve DARA-based immunotherapy in MM.

## Results

### Chemical priming induces CD38 internalization and reduces daratumumab binding in NK cells

We previously demonstrated that 25KbPEI-mediated chemical priming enhanced NK cell cytotoxicity through TRPM2-dependent Ca^2+^ signaling ^13^. However, the upstream mechanism responsible for TRPM2 activation during chemical priming remained unclear. Given that CD38 generates ADPR ^14^, an endogenous TRPM2 agonist ^15^, we sought to determine whether CD38 contributes to chemical priming by examining its surface expression and intracellular localization following 25KbPEI treatment.

Flow cytometric analysis revealed that 25KbPEI treatment progressively reduced surface CD38 expression in NK cells, whereas total CD38 levels remained largely unchanged (Fig. 1A). This differential response suggested that the decrease in surface CD38 reflected its intracellular redistribution rather than a reduction in total protein abundance. Consistent with this possibility, confocal microscopy revealed increased intracellular localization of CD38 in chemically primed NK cells (Chem_NK) compared with control NK cells (C_NK) (Fig. 1B).

**Figure 1.**
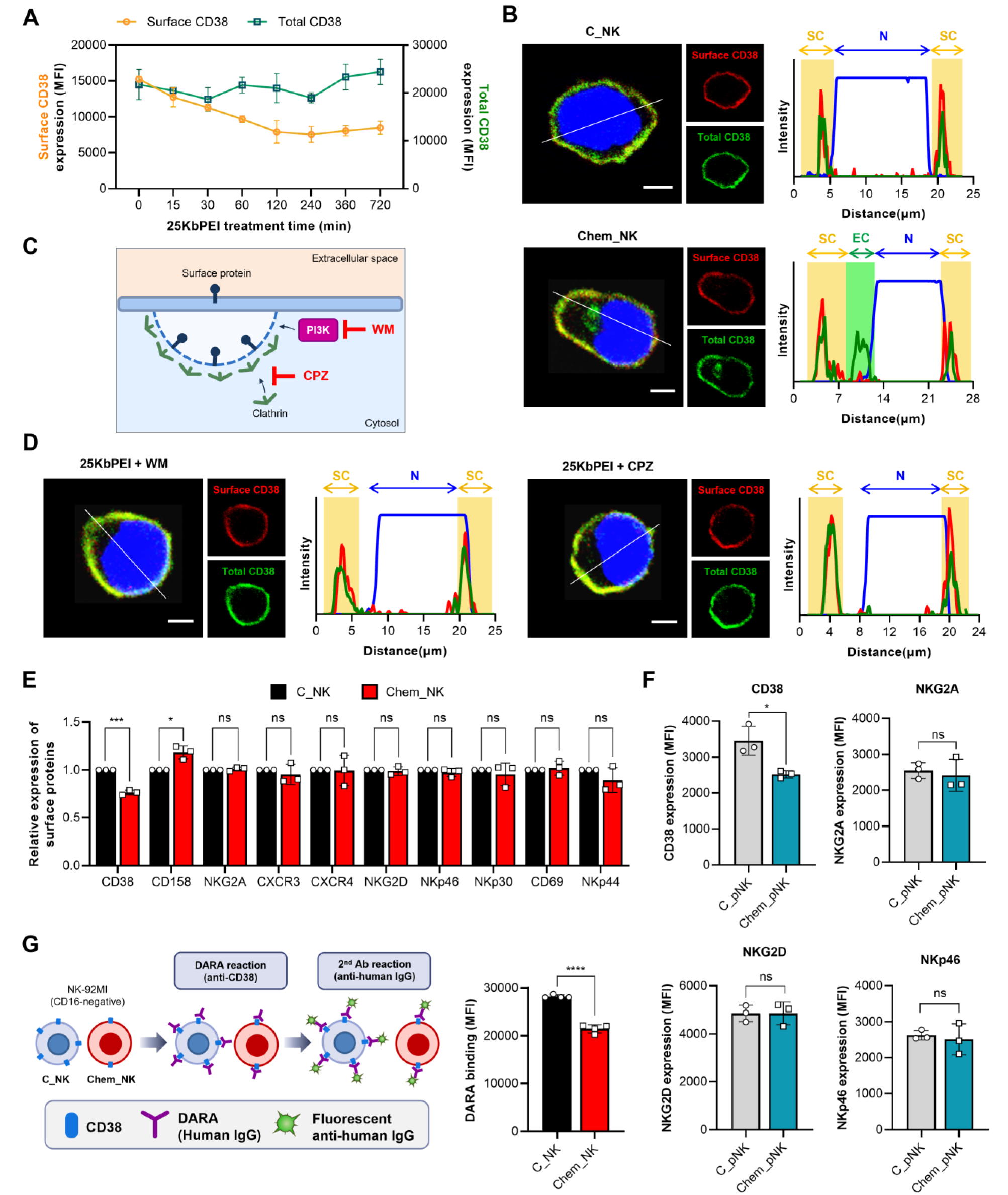
Chemical priming promotes CD38 intracellular redistribution and reduces DARA binding in NK cells. (**A**) Surface and total CD38 expression in NK-92MI cells at the indicated time points following treatment with 25KbPEI (5 μg/mL), analyzed by flow cytometry. (**B**) Representative confocal images and fluorescence intensity profiles showing the subcellular distribution of surface and total CD38 in control NK cells (C_NK) and chemically primed NK cells (Chem_NK). Scale bars, 5 μm (**C**) Schematic illustration of endocytosis-associated processes and the pharmacological inhibitors chlorpromazine (CPZ) and wortmannin (WM). (**D**) Representative confocal images and corresponding fluorescence intensity profiles showing CD38 distribution following 25KbPEI treatment in the presence of CPZ (15 μM) or WM (200 nM). Cells were pretreated with the inhibitors for 1 h. (**E-F**) Surface expressions of selected receptors were analyzed by flow cytometry in NK-92MI cells (E) and primary human NK (pNK) cells (F) 1 h after 25KbPEI (5 μg/mL) treatment. (**G**) Schematic illustration of the daratumumab (DARA)-binding assay and flow cytometric quantification of DARA binding to C_NK and Chem_NK cells following a 10 min incubation with DARA (2 μg/mL). Each experiment was conducted at least three times. Statistical analyses were performed using a two-way ANOVA with Šídák’s multiple comparisons test for (E) and (F), and an unpaired T test for (G). Data are presented as mean ±SD. ns, not significant; \**P* < 0.05; \*\*\**P* < 0.001.

To investigate whether endocytosis contributes to CD38 redistribution, we examined the effects of chlorpromazine (CPZ), an inhibitor of clathrin-mediated endocytosis ^16^, and wortmannin (WM), a PI3K inhibitor that disrupts endocytic trafficking ^17^. Treatment with either inhibitor attenuated the 25KbPEI-induced reduction in surface CD38 expression and its intracellular redistribution (Fig. 1C and D). Quantification of intracellular CD38 staining further supported the involvement of endocytic trafficking in this process (Supplementary Fig. S1). Together, these findings indicate that chemical priming promotes endocytosis-associated redistribution of CD38 from the plasma membrane to intracellular compartments.

We next examined whether 25KbPEI treatment broadly alters NK cell surface receptor expression. Flow cytometric profiling revealed that the reduction in surface CD38 was a prominent feature of chemical priming relative to the changes observed in other NK cell receptors examined (Fig. 1E and F). Notably, surface CD38 expression remained reduced throughout the observation period, indicating that the effect of chemical priming on CD38 surface availability was sustained even after withdrawal of the priming stimulus (Supplementary Fig. S2).

Given that CD38 is the target antigen of DARA, we subsequently investigated whether its reduced surface expression affects antibody binding. Notably, Chem_NK exhibited decreased DARA binding compared with C_NK (Fig. 1G), consistent with reduced surface accessibility of CD38 following chemical priming.

Collectively, these findings demonstrate that chemical priming promotes endocytosis-associated CD38 redistribution without substantially altering total CD38 abundance and is associated with reduced DARA binding to NK cells. This observation prompted us to investigate whether reduced DARA binding could protect chemically primed NK cells from antibody-induced fratricide.

### Chemical priming attenuates daratumumab-induced NK cell fratricide and enhances anti-myeloma efficacy

Having established that chemical priming reduces surface CD38 expression and DARA binding, we next investigated whether this redistribution protects NK cells from DARA-induced fratricide while preserving their antitumor activity. To evaluate antibody-mediated fratricide, we employed CD16-overexpressing NK cells (NK_CD16OE), which are susceptible to DARA-mediated killing through Fc receptor engagement. DARA treatment markedly increased cell death in control (C_NK CD16OE) cells, whereas chemically primed NK (Chem_NK CD16OE) cells exhibited significantly reduced fratricide (Fig. 2A). These findings indicate that chemical priming attenuates DARA-induced NK cell fratricide, consistent with the reduced antibody binding observed following CD38 redistribution.

**Figure 2.**
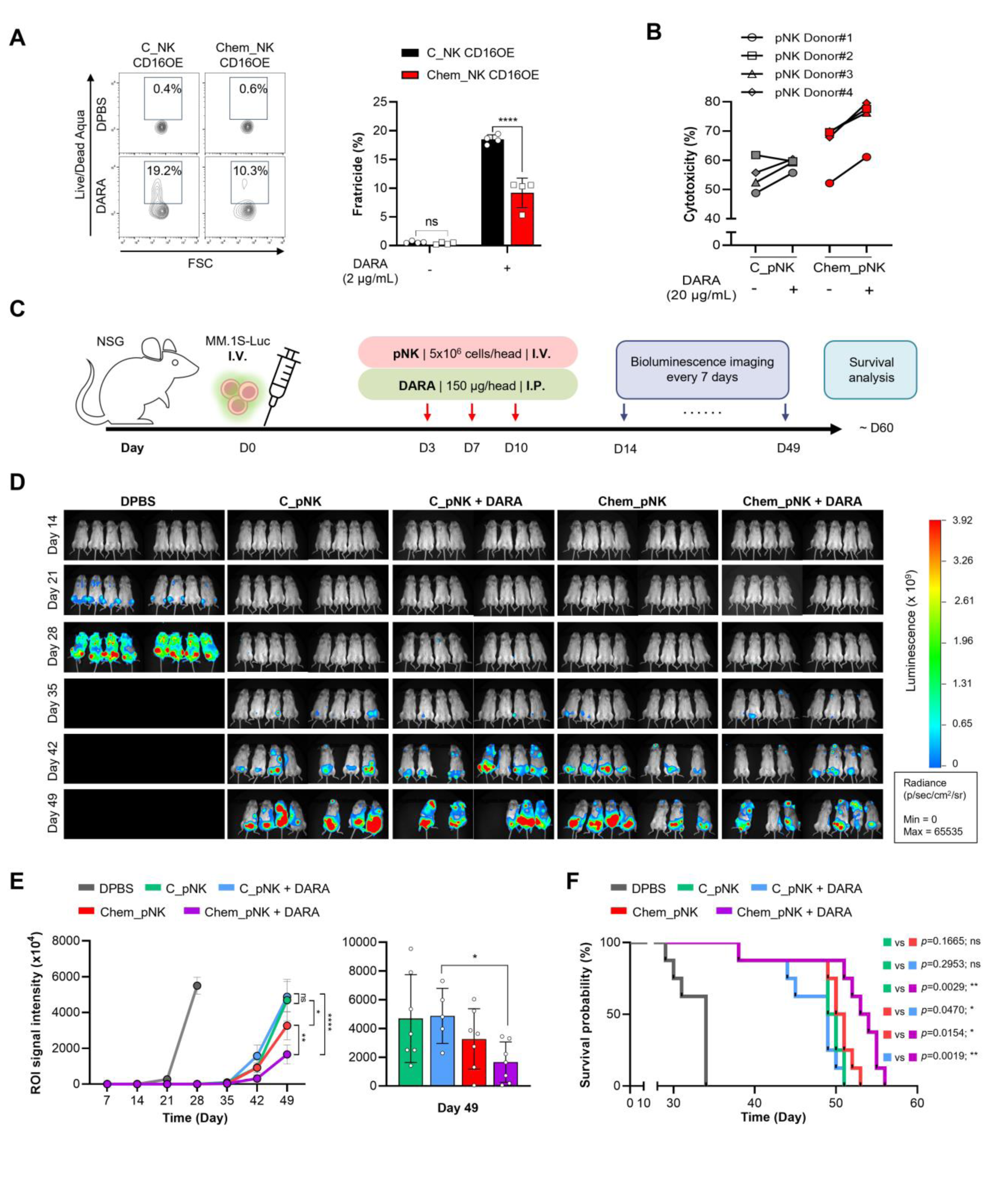
Chemical priming attenuates DARA-induced NK cell fratricide and enhances anti-myeloma efficacy. (**A**) DARA-induced fratricide of control and chemically primed CD16-overexpressing NK-92 cells (C_NK-CD16OE and Chem_NK-CD16OE). Cells were incubated with DARA (2 μg/mL) during co-culture with MM.1S target cells at an effector-to-target (E:T) ratio of 1:3 for 4 h. NK cell death was assessed by flow cytometry using Live/Dead Aqua staining within the CFSE-negative effector cell population. Representative flow cytometry plots and quantification are shown. (**B**) Cytotoxicity of pNK cells from four donors in the presence or absence of DARA (20 μg/mL) was measured using a CFSE/7-AAD assay. Effector cells were cocultured with target cells (MM.1S) at an E:T ratio of 2:1 for 2 h. (**C**) Schematic illustration of the MM.1S xenograft mouse model for assessing the *in vivo* antitumor efficacy of adoptively transferred pNK cells in combination with DARA. Treatment groups included DPBS, C_pNK, Chem_pNK, C_pNK plus DARA, Chem_pNK plus DARA (n=8 per group). (**D**) Representative longitudinal bioluminescence images of tumor-bearing mice in the indicated treatment groups. (**E**) Quantification of tumor-associated bioluminescence over time and comparison of signal intensity on day 49. (**F**) Kaplan-Meier survival curves for the indicated treatment groups. Data are presented as mean ±SD in (A) and mean ±SEM in (E). Statistical analyses were performed using a two-way ANOVA with Šídák’s multiple comparisons test for (A), with Tukey’s multiple comparisons test for the longitudinal analysis in (E), the Mann–Whitney test for day-49 comparison in (E), and the Log-rank (Mantel-Cox) test for (F). ns, not significant; \**P* < 0.05; \*\**P* < 0.01; \*\*\*\**P* < 0.0001.

We next assessed whether chemical priming preserves or enhances NK cell cytotoxicity in the presence of DARA. In primary human NK (pNK) cells obtained from four independent donors, chemical priming increased cytotoxicity against MM.1S cells, and the addition of DARA further enhanced antimyeloma activity (Fig. 2B). Consistent with these observations, chemically primed NK_CD16OE cells combined with DARA exhibited greater cytotoxicity against MM.1S cells across the effector-to-target ratios examined than the other treatment groups (Supplementary Fig. S3). Thus, chemical priming reduced susceptibility to DARA-induced fratricide while maintaining enhanced antimyeloma effector activity.

To determine whether these effects translate into improved therapeutic efficacy *in vivo*, we established a disseminated MM xenograft model by intravenously inoculating MM.1S-Luc cells into NSG mice, followed by administration of control (C_pNK) or chemically primed pNK (Chem_pNK) cells with or without DARA (Fig. 2C). Tumor progression was monitored longitudinally by bioluminescence imaging, and overall survival was evaluated.

Serial bioluminescence imaging revealed progressive tumor expansion in vehicle-treated mice, whereas NK cell-based treatments delayed tumor progression to varying degrees (Fig. 2D). Notably, the combination of Chem_pNK cells and DARA produced the greatest reduction in tumor-associated bioluminescence among the treatment groups, particularly at later stages of disease progression (Fig. 2D and E). Consistent with the imaging results, survival analysis demonstrated prolonged survival in mice receiving Chem_pNK cells together with DARA compared with either Chem_pNK cells alone or C_pNK cells combined with DARA (Fig. 2F). These findings support the therapeutic benefit of combining chemical NK cell priming with DARA in an experimental MM model.

To further explore the clinical relevance of CD38 expression in NK cells during DARA-based therapy, we analyzed longitudinal bone marrow single-cell RNA-sequencing data from patients enrolled in NCT03290950, a phase II clinical trial involving newly diagnosed MM patients treated with daratumumab, carfilzomib, lenalidomide, and dexamethasone (DKRd). Samples collected before treatment (T1) and after eight cycles of DKRd therapy (T2) were compared (Supplementary Fig. S4A and B) ^5^. Analysis of NK cell populations revealed distinct patterns of CD38 transcript expression according to treatment time point and minimal residual disease (MRD) status. At baseline, CD38 expression was higher in NK cells from the MRD-negative group than in those from the MRD-positive group, whereas the opposite pattern was observed after treatment (Supplementary Fig. S4C). Transcriptional profiling further revealed differences in NK cell effector-associated genes between the two groups, with relatively higher expression of several activation- and cytotoxicity-related transcripts, including CD69, GZMB, GZMA, and IFNG, in the MRD-negative group (Supplementary Fig. S4D). Additional differences were observed in the expression of NK cell exhaustion markers, including TIGIT, TIM3, LAG3, and PD-1, at T2 (Supplementary Fig. S4E). Further comparison of NK cell subsets stratified by CD38 expression revealed higher expression of effector-associated genes, including IFNG and GZMB, in CD38^+^ NK cells than in CD38^-^ NK cells (Supplementary Fig. S4F). These findings suggest that CD38 expression is associated with an effector-related transcriptional phenotype in NK cells.

Collectively, these results demonstrate that chemical priming reduces DARA-induced NK cell fratricide while enhancing antimyeloma activity *in vitro* and improving tumor control and prolonging survival when combined with DARA *in vivo*. Together with the CD38 redistribution observed in Fig. 1, these findings support chemical priming as a potential non-genetic approach to improve NK cell compatibility with DARA-based immunotherapy.

### CD38 is required for chemical priming-induced NK cell activation

Our findings demonstrated that chemical priming reduces surface CD38 expression and protects NK cells from DARA-induced fratricide while enhancing their antimyeloma activity. However, whether CD38 itself is required for the enhanced cytotoxic function induced by chemical priming remained unclear. Given that 25KbPEI promotes CD38 internalization without reducing its total abundance, we hypothesized that CD38 redistribution, rather than its elimination, may allow NK cells to retain CD38-dependent signaling functions essential for chemical priming.

To investigate the functional requirement for CD38, we isolated NK cells from wild-type (WT) and CD38-deficient (CD38^-/-^) mice and examined their responses to 25KbPEI treatment. Chemical priming significantly enhanced the cytotoxicity of WT mouse NK cells, whereas this enhancement was abolished in CD38^-/-^ NK cells (Fig. 3A). Notably, CD38 deficiency did not significantly affect basal NK cell cytotoxicity under the experimental conditions examined. We next examined perforin expression, a characteristic feature of chemically primed NK cells ^13^. Consistent with the cytotoxicity results, 25KbPEI treatment significantly increased intracellular perforin expression in WT NK cells, whereas no significant increase was observed in CD38^-/-^ NK cells (Fig. 3B). Basal perforin expression was comparable between WT and CD38^-/-^ NK cells. These findings indicate that CD38 is required for chemical priming-induced enhancement of NK cell cytotoxicity and perforin accumulation, rather than for maintaining their basal levels.

**Figure 3.**
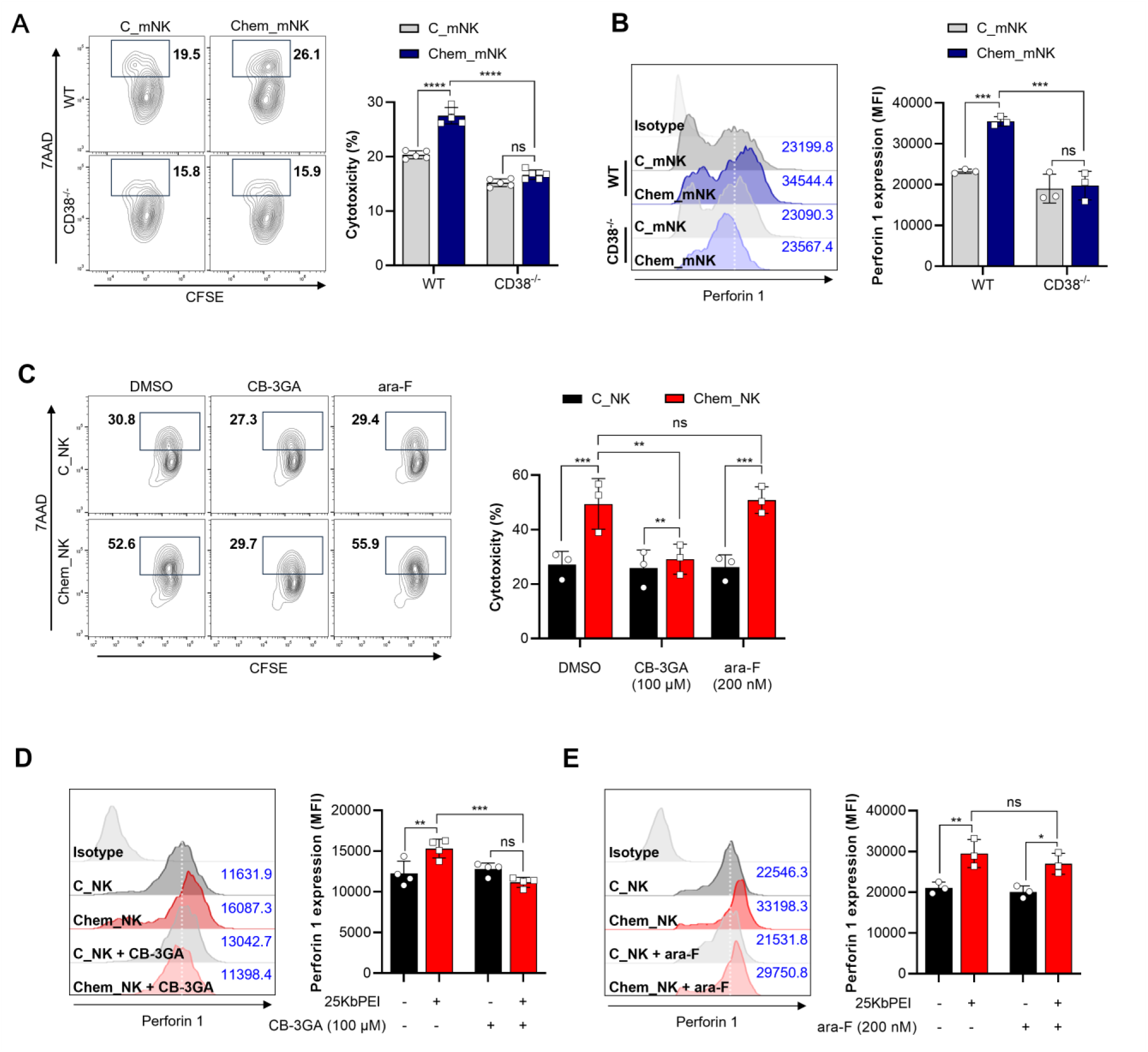
CD38 is required for chemical priming-induced NK cell activation. (**A-B**) Cytotoxicity against B16-F10 target cells (A) and intracellular perforin expressions (B) in primary mouse NK (mNK) cells isolated from wild-type (WT) and CD38-deficient (CD38^-/-^) mice, with or without chemical priming (25KbPEI 1.25 μg/mL, 12 h). Cytotoxicity was assessed using a CFSE/7-AAD assay at an E:T ratio of 10:1 for 4 h, and perforin expressions were measured by flow cytometry. (**C**) Cytotoxicity of NK-92MI cells following chemical priming in the presence or absence of cibacron blue 3GA (CB-3GA) or ara-2’-F-NAD+ (ara-F), meausred using a CFSE/7-AAD assay. Effector cells were cocultured with target cells (MDA-MB-231) at an E:T ratio of 10:1 for 4 h. (**D-E**) Intracellular perforin expressions in NK-92MI cells, following chemical priming in the presence or absence of CB-3GA or ara-F, were analyzed by flow cytometry. Each experiment was conducted at least three times. Statistical analyses were performed using a two-way ANOVA with Šídák’s multiple comparisons test. Data are presented as mean +SD. ns, not significant; \**P* < 0.05; \*\**P* < 0.01; \*\*\**P* < 0.001; \*\*\*\**P* < 0.0001.

Because chemical priming induced CD38 redistribution without reducing its total protein abundance, we next investigated whether CD38 activity in different cellular compartments contributes differently to NK cell priming. To address this question, we employed cibacron blue 3GA (CB-3GA), a cell-permeable inhibitor of CD38 enzymatic activity, and ara-2’-F-NAD^+^ (ara-F), a cell-impermeable CD38 inhibitor that primarily targets cell-surface CD38 activity ^7^. CB-3GA markedly attenuated the enhancement of NK cell cytotoxicity induced by 25KbPEI, whereas ara-F had little effect on this response (Fig. 3C). Consistent with these findings, CB-3GA abolished chemical priming-induced perforin accumulation, whereas ara-F did not significantly affect this response (Fig. 3D and E). These differential inhibitory effects are consistent with a possible contribution of intracellular CD38-associated activity to chemical priming, although the relative contributions of intracellular and cell-surface CD38 cannot be definitely established using these pharmacological inhibitors.

Collectively, these findings demonstrate that CD38 is required for chemical priming-induced enhancement of NK cell cytotoxicity and perforin accumulation. Notably, whereas CD38 redistribution reduces DARA binding and fratricide, complete CD38 deficiency abolishes the functional benefits of chemical priming, suggesting that preservation of CD38-associated signaling is important for the enhanced effector function of Chem_NK cells.

### Chemical priming engages CD38-associated ADPR production and Ca^2+^ signaling in NK cells

Having established that CD38 is required for chemical priming-induced NK cell activation, we next sought to identify the downstream signaling pathway associated with CD38 redistribution. CD38 is a multifunctional NADase involved in the generation of Ca^2+^–mobilizing metabolites, including ADPR, cyclic ADPR (cADPR), and NAADP ^18, 19^. We therefore examined whether 25KbPEI-induced CD38 redistribution was accompanied by changes in intracellular Ca^2+^ signaling. Fluo-4 AM-based measurements revealed that 25KbPEI treatment induced a rapid and sustained increase in intracellular Ca^2+^ levels, reaching approximately 2.5-fold relative to untreated NK cells (Fig. 4A). This increase was significantly attenuated by CB-3GA, whereas ara-F did not suppress the Ca^2+^ response. Furthermore, pretreatment with the endocytic trafficking inhibitors WM or CPZ abolished 25KbPEI-induced Ca^2+^ elevation (Supplementary Fig. S5). Together with their inhibitory effects on CD38 redistribution (Fig. 1C and D), these findings support a functional association between endocytic trafficking, CD38-associated activity, and Ca^2+^ signaling during chemical priming.

**Figure 4.**
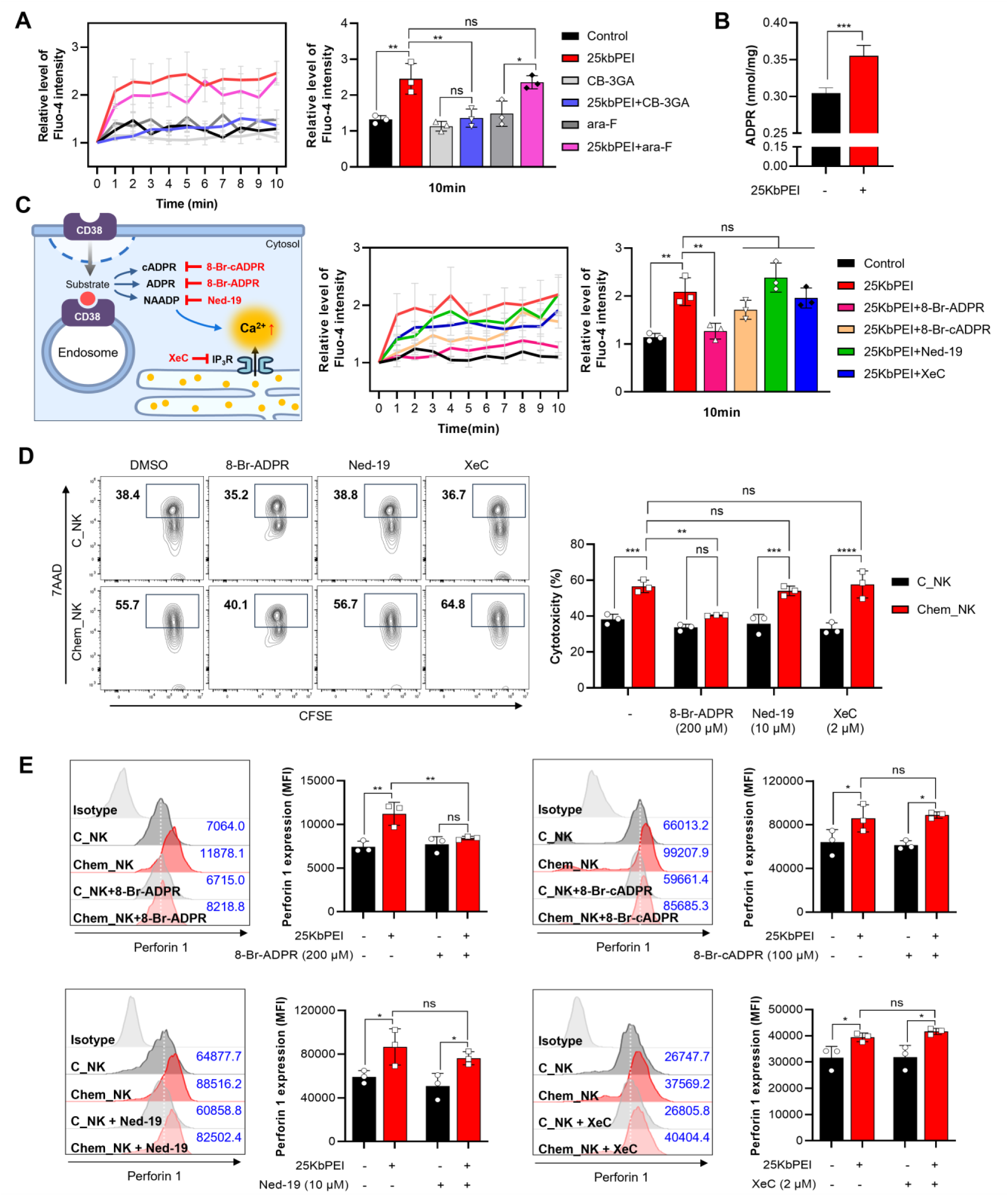
Chemical priming engages CD38-associated ADPR signaling and intracellular Ca^2+^ response in NK cells. (**A**) Intracellular Ca^2+^ responses following 25KbPEI (5 μg/mL) stimulation in the presence or absence of CB-3GA (100 μM) or ara-F (200 nM). Fluo-4 AM fluorescence was monitored by flow cytometry, and fluorescence intensity at 10 min was quantified. (**B**) Intracellular ADPR abundance in NK-92MI cells treated with or without 25KbPEI (5 μg/mL) for 15 min, determined by LC-MS/MS. (**C**) Schematic illustration of CD38-associated ADPR, cADPR, and NAADP signaling and the corresponding pharmacological antagonists. Intracellular Ca^2+^ responses following 25KbPEI stimulation in the presence or absence of 8-Br-ADPR (200 μM), 8-Br-cADPR (100 μM), Ned-19 (10 μM), or XeC (2 μM). Fluo-4 AM fluorescence was monitored by flow cytometry, and fluorescence intensity at 10 min was quantified. (**D**) Cytotoxicity of NK-92MI cells following chemical priming in the presence or absence of 8-Br-ADPR, Ned-19, or XeC, measured using a CFSE/7-AAD assay. Effector cells were cocultured with target cells (MDA-MB-231) at an E:T ratio of 10:1 for 4 h. (**E**) Intracellular perforin expressions in NK-92MI cells, following treatment with 8-Br-ADPR, 8-Br-cADPR, Ned-19, or XeC, were analyzed by flow cytometry. Each experiment was conducted at least three times. Statistical analyses were performed using an ordinary one-way ANOVA with Tukey’s multiple comparisons test for (A) and (C), an unpaired T test for (B), and a two-way ANOVA with Tukey’s multiple comparisons test for (D) and Šídák’s multiple comparisons test for (E). Data are presented as the mean ±SEM for (A) and (C), and mean ±SD for (B), (D), and (E). ns, not significant; \**P* < 0.05; \*\**P* < 0.01; \*\*\**P* < 0.001; \*\*\*\**P* < 0.0001.

To determine whether ADPR production accompanies this response, we measured intracellular ADPR levels following 25KbPEI treatment. ADPR levels were significantly increased in Chem_NK cells compared with untreated controls (Fig. 4B), suggesting that increased ADPR availability may contribute to the Ca^2+^ response induced by chemical priming.

We next examined the relative contributions of distinct Ca^2+^-mobilizing pathways using 8-bromoadenosine diphosphate ribose (8-Br-ADPR), an ADPR antagonist; 8-bromo-cyclic ADPR (8-Br-cADPR), a cADPR antagonist; trans-NED-19 (Ned-19), an inhibitor of NAADP-associated signaling; and xestospongin C (XeC), an inhibitor of IP3 receptor-mediated Ca^2+^ release ^7, 20^. Treatment with 8-Br-ADPR markedly suppressed 25KbPEI-induced Ca^2+^ elevation, whereas 8-Br-cADPR produced a less pronounced effect. In contrast, Ned-19 and XeC did not significantly attenuate this response (Fig. 4C). These findings suggest that ADPR-associated signaling plays a major role in the Ca^2+^ response to chemical priming.

We next investigated whether these signaling pathways contribute to the functional enhancement of NK cells. Consistent with the Ca^2+^ signaling results, 8-Br-ADPR markedly attenuated 25KbPEI-induced cytotoxic enhancement, whereas Ned-19 and XeC had no significant effect on this response (Fig. 4D). Similarly, 8-Br-ADPR suppressed chemical priming-induced perforin accumulation, an effect not observed with 8-Br-cADPR, Ned-19, or XeC (Fig. 4E).

Collectively, these findings demonstrate that chemical priming is accompanied by increased intracellular ADPR production and engages an ADPR-associated Ca^2+^ signaling pathway that contributes to perforin accumulation and enhanced NK cell cytotoxicity. Together with the CD38 dependency established in Figure 3, these results support a functional link between CD38 redistribution and ADPR-associated signaling during NK cell chemical priming.

### TRPM2-dependent Ca^2+^ signaling is required for priming-induced NK cell activation

Having established that ADPR-associated signaling contributes to chemical priming-induced Ca^2+^ elevation, we next investigated whether TRPM2, an ADPR-responsive Ca^2+^-permeable channel, mediates this response. TRPM2 has been reported to localize to both plasma and lysosomal membranes and to participate in intracellular Ca^2+^ mobilization ^21^. To examine the involvement of TRPM2 in chemical priming, NK cells were pretreated with N-(p-amylcinnamoyl) anthranilic acid (ACA) or 2-aminoethoxydiphenyl borate (2-APB), both of which have been shown to inhibit TRPM2 channel activity ^22, 23^. Both inhibitors nearly abolished the 25KbPEI-induced increase in intracellular Ca^2+^ levels (Fig. 5A). We next assessed whether inhibition of TRPM2-associated signaling affected NK cell effector function. ACA suppressed chemical priming-induced perforin accumulation (Fig. 5B), while both ACA and 2-APB attenuated the enhancement of NK cell cytotoxicity following 25KbPEI treatment (Supplementary Fig. S6). These findings implicate TRPM2-associated Ca^2+^ signaling in the functional enhancement of chemically primed NK cells.

**Figure 5.**
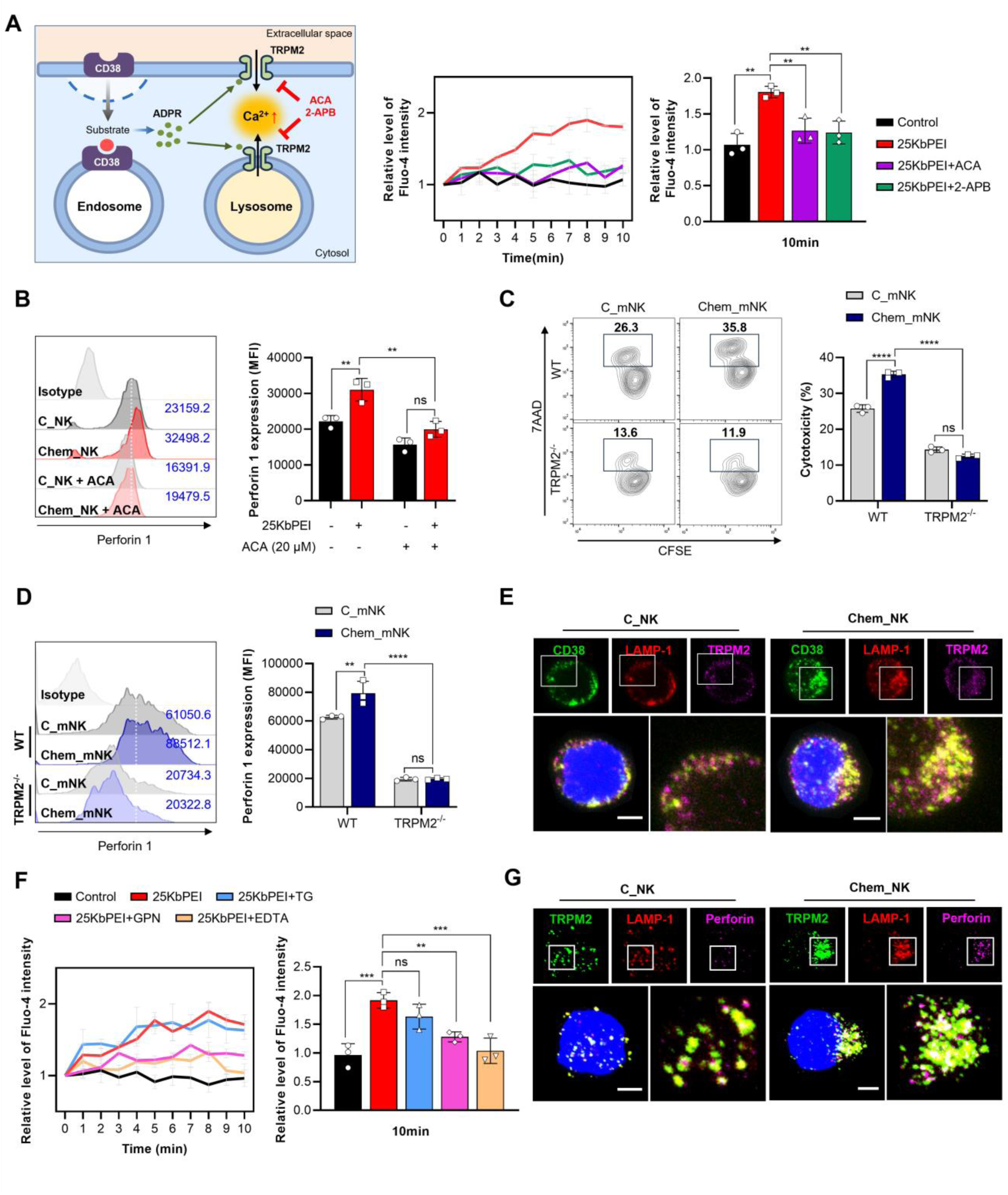
TRPM2-dependent Ca^2+^ signaling is required for chemical priming-induced NK cell activation. (**A**) Schematic representation of CD38-associated ADPR signaling and TRPM2-dependent Ca^2+^ regulation, together with the TRPM2-associated inhibitors N-(p-amylcinnamoyl) anthranilic acid (ACA) and 2-aminoethyl diphenylborinate (2-APB). Intracellular Ca^2+^ responses following 25KbPEI stimulation in the presence or absence of ACA (20 µM) or 2-APB (50 µM). Fluo-4 AM fluorescence was monitored by flow cytometry, and fluorescence intensity at 10 min was quantified. (**B**) Perforin expressions, following treatment with ACA, were analyzed by flow cytometry. (**C-D**) Cytotoxicity against B16-F10 target cells (C) and intracellular perforin expressions (D) in mNK cells isolated from WT and TRPM2⁻/⁻ mice, with or without chemical priming(25KbPEI 1.25 μg/mL, 12 h). Cytotoxicity was assessed using a CFSE/7-AAD assay at an E:T ratio of 10:1 for 4 h. and perforin expressions were measured by flow cytometry. (**E**) Representative confocal images showing the subcellular distribution of CD38 (green), LAMP-1 (red), and TRPM2 (magenta) in C_NK and Chem_NK. Nuclei were counterstained with DAPI (blue), and boxed regions are shown at higher magnification. Scale bars, 5 μm. (**F**) Intracellular Ca^2+^ responses following 25KbPEI stimulation in the presence or absence of gly-Phe-β-naphthylamide (GPN; 200 µM), thapsigargin (TG; 250 nM), or EDTA (2 mM). Fluo-4 AM fluorescence was monitored by flow cytometry, and fluorescence intensity at 10 min was quantified. (**G**) Representative confocal images showing the subcellular localization of TRPM2 (green), LAMP-1 (red), and perforin (magenta) in C_NK and Chem_NK. Nuclei were counterstained with DAPI (blue). Scale bars, 5 μm. Each experiment was conducted at least three times. Statistical analyses were performed using an ordinary one-way ANOVA with Tukey’s multiple comparisons test for (A) and (F), a two-way ANOVA with Šídák’s multiple comparisons test for (B), (C), and (D). Data are presented as the mean ±SEM for (A) and (F), and mean ±SD for (B), (C), and (D). ns, not significant; \*\**P* < 0.01; \*\*\**P* < 0.001. \*\*\*\**P* < 0.0001.

To further establish the requirement for TRPM2, we isolated NK cells from WT and TRPM2-deficient (TRPM2^-/-^) mice and examined their responses to 25KbPEI treatment. Chemical priming significantly enhanced the cytotoxicity of WT NK cells, whereas this enhancement was absent in TRPM2^-/-^ NK cells (Fig. 5C). Similarly, 25KbPEI treatment increased intracellular perforin expression in WT NK cells but failed to induce a corresponding increase in TRPM2^-/-^ NK cells (Fig. 5D). These genetic findings, together with the pharmacological inhibition results, demonstrate that TRPM2 is required for chemical priming-induced enhancement of NK cell cytotoxicity and perforin accumulation.

Given the reported localization of TRPM2 to intracellular membranes, we next examined the spatial relationship among CD38, TRPM2, and lysosomal compartments. Confocal microscopy revealed overlapping signals of CD38, TRPM2, and the lysosomal marker LAMP-1 in Chem_NK cells (Fig. 5E). Compared with C_NK cells, Chem_NK cells displayed more prominent intracellular CD38 staining, with overlapping signals observed in LAMP-1-positive regions containing TRPM2. These observations suggest that CD38 redistribution is accompanied by a spatial association with TRPM2-containing intracellular compartments, providing a potential link between CD38 trafficking and intracellular Ca^2+^ signaling.

To investigate the sources of Ca^2+^ contributing to this response, we examined the effects of thapsigargin (TG), which depletes endoplasmic reticulum (ER) Ca^2+^ stores; glycyl-L-phenylalanine 2-naphthylamide (GPN), which disrupts lysosomal compartments; and EDTA, which reduces extracellular Ca^2+^ availability ^24^. The 25KbPEI-induced Ca^2+^ response was largely preserved following TG treatment but was substantially suppressed by GPN or EDTA (Fig. 5F). These findings suggest that lysosome-associated processes and extracellular Ca^2+^ availability contribute to chemical priming-induced Ca^2+^ signaling, whereas the contribution of TG-sensitive ER Ca^2+^ stores appears comparatively limited.

Finally, we examined the spatial relationship between TRPM2 and perforin-containing lytic granules. Confocal imaging revealed overlapping TRPM2, LAMP-1, and perforin signals, with more prominent intracellular clustering of these signals following chemical priming (Fig. 5G). These observations suggest a spatial association between TRPM2-containing intracellular compartments and perforin-positive granules during NK cell priming.

Collectively, these findings demonstrate that TRPM2 is required for chemical priming-induced enhancement of NK cell cytotoxicity and perforin accumulation. Together with the CD38 dependency and ADPR-associated Ca^2+^ signaling established in Figure 3 and 4, these results support a CD38-ADPR-TRPM2 signaling axis that contributes to the enhanced effector function of Chem_NK cells.

### Ca²⁺-dependent signaling coordinates AMPK activation and lytic granule convergence during NK cell priming

Having established that CD38-associated ADPR signaling and TRPM2-mediated Ca^2+^ mobilization contribute to chemical priming, we next investigated the downstream mechanisms responsible for enhanced NK cell effector function. Given the importance of lytic granule organization in NK cell cytotoxicity, we examined whether 25KbPEI-induced Ca^2+^ signaling is associated with changes in AMPK activation and intracellular granule positioning. AMPK has been implicated in the regulation of cytotoxic lymphocyte function and cytoskeletal dynamics ^25^. Western blot analysis revealed a time-dependent increase in AMPK phosphorylation at Thr^172^ following 25KbPEI treatment, indicating AMPK activation during chemical priming (Fig. 6A).

**Figure 6.**
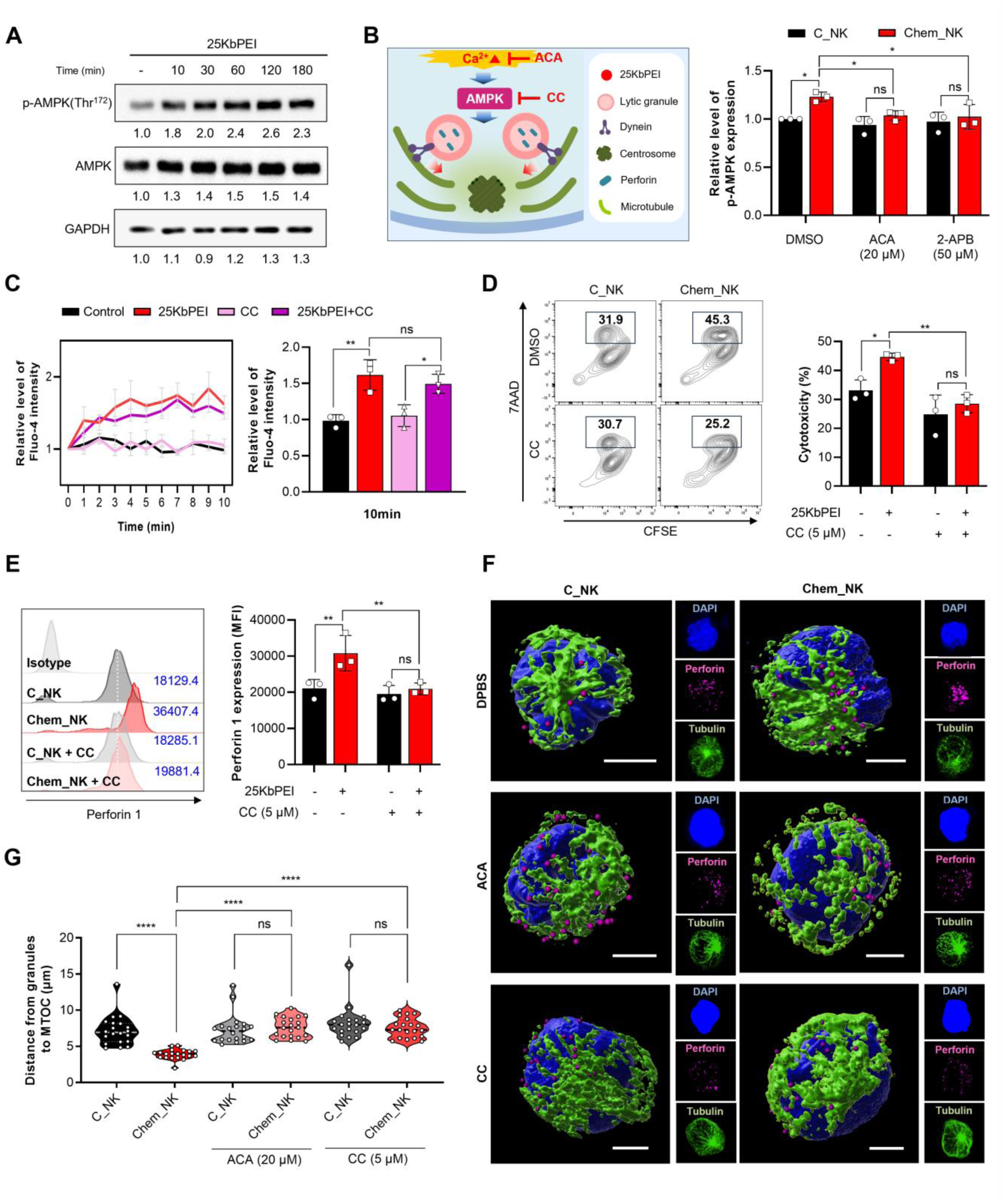
Ca²⁺-dependent AMPK-associated signaling and lytic granule convergence contribute to the pre-armed state of chemically primed NK cells. (**A**) Immunoblot analysis of phosphorylated AMPK (Thr^172^), total AMPK, and GAPDH in NK-92MI cells following treatment with 25KbPEI (5 μg/mL) for the indicated times. (**B**) Schematic illustration of Ca^2+^-associated AMPK signaling and lytic granule organization, together with the pharmacological inhibitors ACA and compound C (CC). AMPK phosphorylation (p-Thr^172^) following 25KbPEI treatment in the presence or absence of ACA or 2-APB was analyzed by flow cytometry. (**C**) Intracellular Ca^2+^ responses in NK-92MI cells following 25KbPEI stimulation in the presence or absence of CC (5 µM). Fluo-4 AM fluorescence was monitored by flow cytometry, and fluorescence intensity at 10 min was quantified. (**D**) Cytotoxicity of NK-92MI cells following chemical priming in the presence or absence of CC, measured using a CFSE/7-AAD assay. Effector cells were cocultured with target cells (MDA-MB-231) at an E:T ratio of 10:1 for 4 h. (**E**) Intracellular perforin expressions in NK-92MI cells, following treatment with CC, were analyzed by flow cytometry. (**F**) Representative confocal images and three-dimensional reconstructions of perforin-containing lytic granules and microtubules in C_NK and Chem_NK under control conditions or following pretreatment with ACA (20 µM) or CC (5 µM). Perforin (magenta), tubulin (green) and nuclei (blue) were visualized using the indicated fluorescent markers, and images were reconstructed using Imaris software. Scale bar, 5 µm. (**G**) Quantification of the distances between perforin-containing granules and the MTOC under the indicated treatment conditions. Each dot point represents the mean granule-to-MTOC distance within an individual cell. Each experiment was conducted at least three times. Statistical analyses were performed using a two-way ANOVA with Šídák’s multiple comparisons test for (B), (D), and (E), an ordinary one-way ANOVA with Tukey’s multiple comparisons test for (C) and (F). Data are presented as the mean ±SD for (B), (D), (E), and (F), and ±SEM for (C). ns, not significant; \**P* < 0.05; \*\**P* < 0.01; \*\*\*\**P* < 0.0001.

To determine whether AMPK activation depends on TRPM2-associated Ca^2+^ signaling, NK cells were pretreated with ACA or 2-APB before 25KbPEI stimulation. Both inhibitors suppressed the increase in AMPK phosphorylation induced by chemical priming (Fig. 6B), suggesting that TRPM2-associated Ca^2+^ signaling contributes to AMPK activation. We next examined whether AMPK activity is required for the upstream Ca^2+^ response. Treatment with the AMPK inhibitor compound C (CC) did not significantly affect 25KbPEI-induced intracellular Ca^2+^ elevation (Fig. 6C), consistent with AMPK functioning downstream of the Ca^2+^ response.

We then investigated whether AMPK activity contributes to the functional enhancement of Chem_NK cells. CC attenuated the increase in NK cell cytotoxicity induced by 25KbPEI (Fig. 6D). Similarly, AMPK inhibition suppressed chemical priming-induced perforin accumulation (Fig. 6E). Together, these findings indicate that AMPK-associated signaling contributes to enhanced cytotoxicity and perforin accumulation during chemical priming.

We next investigated whether TRPM2-associated Ca^2+^ signaling and AMPK activity contribute to lytic granule convergence during chemical priming. Lytic granule convergence toward the microtubule-organizing center (MTOC) is an important step in the organization of the cytolytic machinery before polarization toward the immunological synapse ^26–28^. Confocal microscopy revealed a more concentrated distribution of perforin-positive granules around the MTOC in Chem_NK cells compared with C_NK cells (Fig. 6F). Quantification of granule-to-MTOC distances confirmed that chemical priming significantly promoted granule convergence, whereas a corresponding reduction was not observed following treatment with either ACA or CC (Fig. 6G). These findings suggest that both TRPM2-associated Ca^2+^ signaling and AMPK activity contribute to chemical priming-induced lytic granule convergence.

Collectively, these findings indicate that TRPM2-associated Ca^2+^ signaling contributes to AMPK activation, perforin accumulation, and lytic granule convergence during chemical priming. Together with the preceding findings, these results support a model in which CD38 redistribution is linked to the establishment of a pre-armed, ready-to-fight state in NK cells before target cell engagement.

## Discussion

Our study identifies CD38 redistribution as a potential strategy to reconcile two seemingly opposing requirements for effective NK cell-based immunotherapy: reducing susceptibility to DARA-induced fratricide while preserving the signaling machinery required for chemical priming. Although surface CD38 renders NK cells vulnerable to DARA-mediated elimination, CD38 also contributes to the acquisition of enhanced cytotoxic function following 25KbPEI stimulation. Our findings suggest that the functional consequences of CD38 expression depend not only on its abundance but also on its subcellular distribution. By functionally decoupling CD38 surface accessibility from CD38-associated signaling, our findings provide a mechanistic framework for improving NK cell function in the context of CD38-targeted immunotherapy.

This concept has potential relevance to DARA-based immunotherapy, in which NK cells contribute to antitumor activity but are also susceptible to treatment-associated depletion. Previous studies have demonstrated the therapeutic potential of CD38-deficient NK cells in overcoming DARA-induced fratricide and enhancing anti-myeloma activity ^10^. Our findings complement these efforts by highlighting CD38 redistribution as a distinct approach that preserves total CD38 expression while reducing its surface accessibility. The requirement for CD38 in 25KbPEI-induced priming, despite its dispensability for basal NK cell effector function under the conditions examined, further illustrates the context-dependent contribution of CD38 to NK cell activation. Supporting the potential functional relevance of CD38 expression, our clinical transcriptomic analysis revealed an association between CD38 expression and effector-associated transcriptional features in NK cells (Supplementary Fig. S4F), highlighting the potential importance of preserving functional NK cell populations during DARA-based therapy.

Mechanistically, our findings implicate endocytosis-associated CD38 redistribution and intracellular CD38-associated signaling in chemical priming. Although the molecular basis and selectivity of 25KbPEI-induced CD38 trafficking remain to be established, the accompanying increase in intracellular ADPR and activation of TRPM2-dependent Ca^2+^ signaling indicate that CD38-associated signaling remains functional despite reduced surface CD38 expression. CD38 is an NAD^+^-metabolizing enzyme, and ADPR is a recognized activator of TRPM2, providing a plausible biochemical framework for this response. The involvement of lysosome-associated processes and extracellular Ca^2+^ availability further suggests that chemical priming engages multiple components of Ca^2+^ regulation. Together, these observations support a role for CD38-associated intracellular signaling in NK cell activation beyond its surface accessibility to DARA.

A particularly important consequence of this signaling response is the establishment of a pre-armed cytotoxic state before target cell engagement. Chemical priming is associated with AMPK activation, increased perforin abundance, and convergence of lytic granules toward the MTOC. Rather than representing independent responses, these changes may collectively enhance the readiness of NK cells to execute cytotoxicity upon target recognition. The positioning of lytic granules is particularly relevant because efficient granule organization contributes to the rapid deployment of cytotoxic machinery ^27^. Together, these findings suggest that Ca^2+^-dependent AMPK-associated signaling and the spatial organization of cytotoxic machinery contribute to the enhanced cytotoxic readiness of chemically primed NK cells.

The therapeutic significance of this approach is supported by the enhanced antitumor efficacy of chemically primed NK cells combined with DARA in the MM.1S xenograft model. By reducing susceptibility to DARA-induced fratricide while enhancing NK cell cytotoxic responsiveness, chemical priming provides a rationale for integrating CD38 redistribution with antibody-based immunotherapy. These findings support further investigation of this strategy as a complementary approach to improving DARA-based treatment, particularly in settings where preservation of NK cell function is critical.

In conclusion, our study highlights CD38 subcellular localization as an important determinant of NK cell responses to chemical priming and CD38-targeted immunotherapy. We propose a model in which 25KbPEI-induced CD38 redistribution limits DARA accessibility while preserving CD38-associated ADPR-TRPM2-Ca^2+^ signaling, thereby supporting AMPK-associated activation and the organization of cytotoxic machinery (Fig. 7). These findings establish a conceptual framework in which modulation of receptor localization, without genetic modification, may offer an additional approach to optimizing NK cell-based immunotherapy.

**Figure 7.**
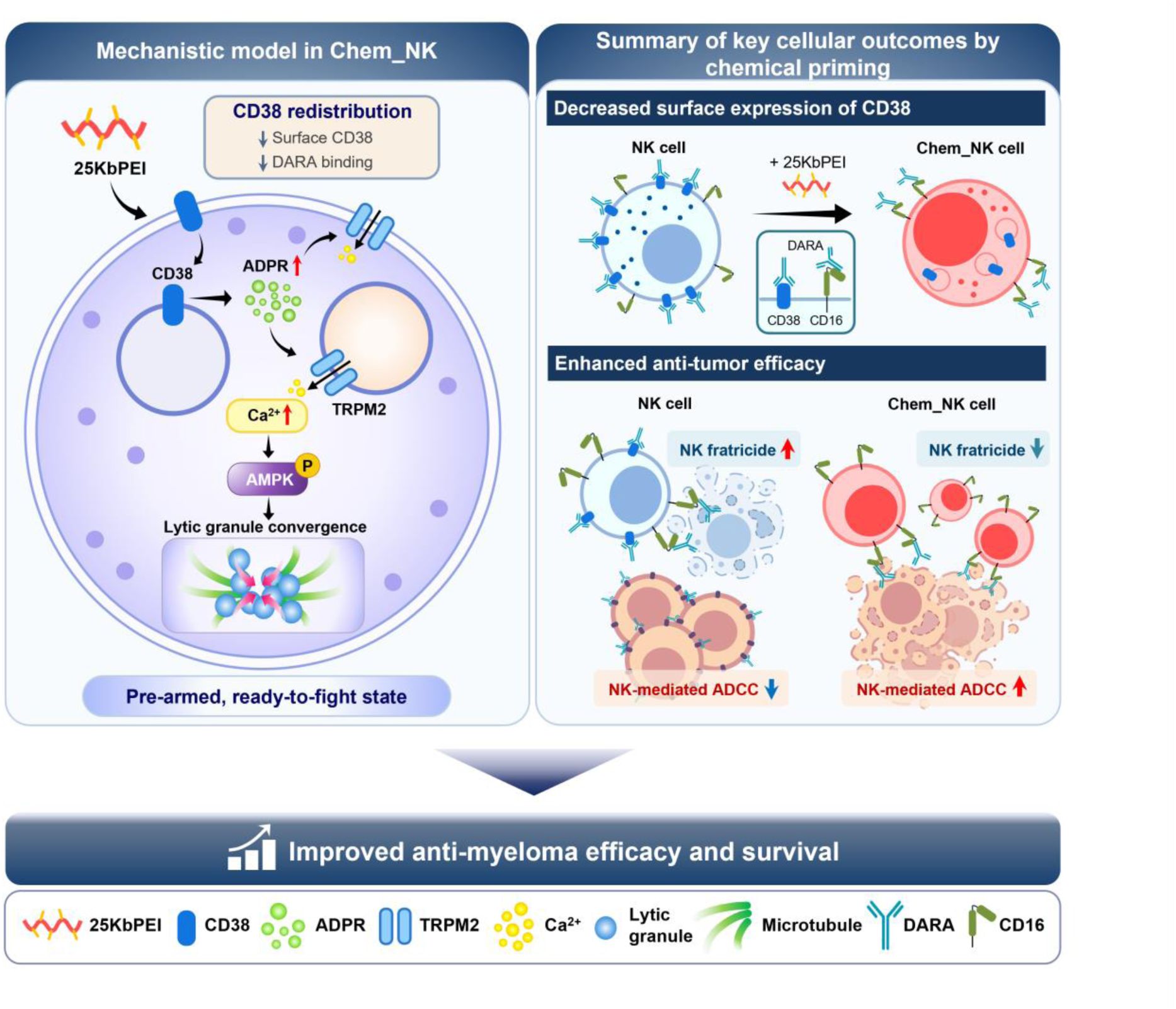
Proposed model of CD38-associated NK cell chemical priming and its therapeutic implications for DARA-based immunotherapy. 25KbPEI-induced CD38 redistribution reduces surface accessibility to DARA, attenuating NK cell fratricide while preserving CD38-associated ADPR-TRPM2-Ca^2+^ signaling. This signaling supports AMPK activation, perforin accumulation, and lytic granule convergence, establishing a pre-armed cytotoxic state that enhances NK cell antitumor activity in combination with DARA.

## Materials and Methods

### Cell culture

The human breast cancer cell line MDA-MB-231 and the melanoma cancer cell line B16-F10 were purchased from the American Type Culture Collection (ATCC). These cells were cultured in Dulbecco’s Modified Eagle Medium (DMEM; 11995073, Gibco/Life Technologies, Grand Island, NY, USA) supplemented with 10% fetal bovine serum (FBS; TFS-12483020, Gibco/Life Technologies) and 1% penicillin/streptomycin (PS; 15140122, Gibco/Life Technologies). The human MM cell line MM.1S and MM.1S-Luc were kindly provided by Prof. Sun-Young Kong (National Cancer Center, Republic of Korea). Both MM cell lines were cultured in Roswell Park Memorial Institute (RPMI) 1640 Medium (11875119; Gibco/Life Technologies) supplemented with 20% FBS and 1% PS. The human NK cell line NK-92MI was purchased from ATCC. NK-92 cell line, engineered to overexpress CD16, was kindly provided by Prof. Yong Wha Moon (CHA University, Republic of Korea). Both NK cell lines were cultured in Alpha Minimum Essential Medium (MEM α; 12561056, Gibco/Life Technologies) containing 2 mM L-glutamine (GIB-25030-81, Gibco/Life Technologies), 0.1 mM 2-mercaptoethanol (21985-023, Gibco/Life Technologies), 0.02 mM folic acid (F8758, Sigma-Aldrich), 0.2 mM myo-inositol (I7508, Sigma-Aldrich), 12.5% FBS, and 1% PS. All cells were cultured at 37 °C in a 5% CO₂ incubator.

### Primary cell culture

Mouse primary NK cells were isolated from splenocytes using a Mouse NK Cell Isolation Kit (Miltenyi Biotec, Rhineland, Germany) and cultured in RPMI 1640 medium supplemented with 10% FBS and 1% PS in the presence of recombinant mouse IL-2 (212-12; 100 ng/mL, Peprotech, NJ, USA) and IL-15 (212-15; 10 ng/mL, Peprotech). Human primary NK (pNK) cells (purity >95%) were isolated from peripheral blood mononuclear cells (PBMCs) obtained from healthy volunteers (n=4; mixed sex; aged 22-35 years). PBMCs were separated using Ficoll-Paque PLUS (17-1440-02, Cytiva, MA, USA) and SepMate-5ubes (STEMCELL Technologies, Vancouver, Canada), followed by purification using an NK Cell Isolation Kit (Miltenyi Biotec). The pNK cells were cultured in Advanced RPMI 1640 medium (12366012, Gibco/Life Technologies) with GlutaMAX-I (A1286001, Gibco/Life Technologies), 10% FBS, and 1% PS, and were stimulated with recombinant human IL-2 (200-02; 10 ng/mL, Peprotech) and IL-15 (200-15; 5 ng/mL, Peprotech) for 7 days. All donors provided written informed consent, and the study was approved by the institutional review board of Bundang CHA Medical Center (permit number: 2025-03-052-003). All cells were cultured at 37 °C in a humidified incubator with 5% CO₂.

### Mice

All animal experiments were conducted in compliance with protocols approved by the Institutional Animal Care and Use Committee of CHA University (IACUC240127). *CD38^−/−^* mice (B6.129P2-Cd38^tm/Lud^) were purchased from Jackson Laboratory (Bar Harbor, ME, USA). TRPM2^−/−^ mice were kindly provided by Mori (Kyoto University, Kyoto, Japan). NSG mice were purchased from JA Bio (Gyeonggi-do, Republic of Korea) and maintained in a semi-specific pathogen-free facility at CHA University (Seongnam, Korea). Animal-based procedures followed the NIH guidelines for the care and use of laboratory animals.

### Chemical reagents

25KbPEI (Sigma-Aldrich, MO, USA) was dissolved in ultra-pure distilled water to a concentration of 5 mg/mL. RITC-25KbPEI was generated by tagging 25KbPEI with rhodamine B isothiocyanate (RITC). Reagents and inhibitors were used at concentrations shown in figure legends.: Wortmannin (W1628), chlorpromazine (C8138), cibacron blue-3GA (B1064), trans Ned-19 (SML2830-5MG), 2-Aminoethyl diphenylborinate (D9754) and thapsigargin (T9033) were from Sigma-Aldrich; 8-Br-ADPR (B 051) and ara-2’-F-NAD^+^ (D 148) were from Biolog Life Science Institute (Bremen, Germany); 8-Br-cADPR (sc-201514) and gly-Phe β-naphthylamide (sc-252858) were from Santa Cruz Biotechnology (Dallas, TX, USA); Xestospongin C (HY-103312), *N*-(*p*-amylcinnamoyl) anthranilic acid (HY-118628), and compound C (HY-13418A) were from MedChemExpress (Monmouth Junction, NJ, USA); 0.5 M ethylenediaminetetraacetic acid (C-9007) was from Bioneer (Daejeon, Republic of Korea).

### CD38 internalization assay

Analysis of surface CD38 expression on NK cells following 25KbPEI treatment was performed based on previously reported methods ^24^. NK-92MI cells were immunostained with an anti-CD38 antibody (356610, Biolegend, San Diego, CA, USA) at 4 °C for 15 min. After staining, cells were subjected to a recovery incubation at 37 °C for 30 min. Subsequently, NK cells were stimulated with 25KbPEI and cultured at 37 °C for the indicated time points. Cells were then harvested and fixed with 1% paraformaldehyde (PFA) for 15 min. To assess total CD38 expression, cells were fixed as described above and permeabilized using 1X FOXP3 Perm buffer (353097, Biolegend) for 20 min, followed by intracellular staining with anti-CD38 antibody (356630, Biolegend) for 30 min. After washing, cells were resuspended in FACS buffer (DPBS containing 0.09% sodium azide and 2% FBS) and analyzed using a CytoFLEX flow cytometer (Beckman Coulter, Brea, CA, USA). CD38 expression levels were quantified as mean fluorescence intensity (MFI).

### Flow cytometry analysis

Cells were fixed with 1% PFA for 15 min, permeabilized with 1X FOXP3 Perm Buffer (Biolegend) for 20 min at room temperature and then washed with FACS buffer. The following antibodies were used to stain intracellular proteins: APC-conjugated anti-human perforin antibody (308112), PE anti-mouse perforin antibody (154306), APC mouse IgG2b, κ isotype Ctrl antibody (400322), PE rat IgG2a, κ isotype Ctrl antibody (400508, BioLegend), anti-phospho-AMPKα (Thr-172) (40H9) rabbit monoclonal antibody (2535S, Cell Signaling Technology, MA, USA), and Goat anti-rabbit IgG (H+L) cross-adsorbed secondary antibody, Alexa Fluor™ 488 (A-11008, Invitrogen, MA, USA). Fluorescence-labeled cells were analyzed using CytoFLEX flow cytometer (Beckman Coulter) and data were collected using FlowJo software (Treestar).

### Confocal microscopy and immunofluorescence

Cells were fixed with 1% PFA for 15 min and permeabilized with 1X FOXP3 Perm Buffer (Biolegend) for 20 min at room temperature. Cells were then stained with appropriate antibodies diluted in FACS buffer for 30 min at room temperature. The following antibodies were used to stain cell surface and intracellular proteins: FITC-conjugated anti-human CD38 antibody (356610), PE/Dazzle 594-conjugated anti-human CD38 antibody (356630), Alexa Fluor® 594-conjugated anti-tubulin-α antibody (617910), and APC-conjugated anti-human perforin antibody (BioLegend). Cells were counterstained with DAPI (62248, Invitrogen) and CellMask™ Plasma Membrane Stains (C10046, Invitrogen) for 30 min. Imaging was performed using an Olympus FV3000 confocal microscope (Olympus, Tokyo, Japan) fitted with a 60× objective. 3D reconstructions were generated using Imaris (Oxford Instruments, Abingdon, UK) software based on perforin and tubulin signals. The spots measurement tool was employed to identify perforin granules, and the signals from perforin and the MTOC (defined as the intersection point of tubulin signals) were rendered to measure their distances.

### Cytotoxicity assay

NK cell-mediated cytotoxicity was assessed using the CFSE/7-AAD assay. Target cells were incubated with 1 µM Carboxyfluorescein diacetate succinimidyl ester (CFSE; C34554, Invitrogen) for 20 min at 37°C. CFSE-labeled target cells were co-cultured with effector cells at the indicated E:T ratio for 4 h at 37°C in a 5% CO2 incubator. Then, cells were harvested, stained with 7-Aminoactinomycin D (7-AAD; A1310, Invitrogen), and fixed with 1% PFA. The proportion of lysed target cells among total cells was measured using CytoFLEX flow cytometer (Beckman Coulter) and data were collected using FlowJo software (Treestar).

### LC-MS/MS measurement of ADPR

NK-92MI cells were incubated with 25KbPEI for 15 min at 37°C, washed with DPBS, and frozen with liquid nitrogen to stop the reaction. The cells were sonicated with 5% trichloroacetic acid, and precipitates were removed by centrifugation at 20,000 x *g* for 10 min. Supernatants were loaded onto a Waters ACQUITY UPLC system coupled to a Waters Xevo TQ-S mass spectrometer and separated using a BEH Amide column (Waters ACQUITY UPLC BEH Amide, 130 Å, 1.7 μm, 2.1 mm × 50 mm). The ADPR level was measured using LC-MS/MS as described previously ^7, 29^.

### Intracellular calcium measurement

Cells were incubated with the calcium-sensitive fluorochrome Fluo-4 AM (F14201, Invitrogen) for 30 min at 37°C. After washing, cells were pre-incubated with certain reagents under the conditions described in the figure legends. The calcium flux peak was measured using flow cytometry in Fluo-4 AM-labeled cells after addition of 25KbPEI.

### Immunoblot

Cells were lysed in cell lysis buffer (9803S, Cell Signaling Technology) supplemented with a protease and phosphatase inhibitor cocktail (87786, Thermo Fisher Scientific). Protein concentration was measured using a Pierce BCA Protein Assay Kit (23228, Thermo Fisher Scientific). Cell lysates were separated in acrylamide gels and transferred to polyvinylidene difluoride membranes (1620177, Bio-Rad). After blocking in bovine serum albumin (BSA) for 1 h at room temperature, the membrane was incubated overnight at 4 °C with appropriate primary antibodies, followed by incubation for 1 h at room temperature with the secondary antibody. Immunoblots were imaged by enhanced chemiluminescence (ECL).

### Fratricide assay

DARA-mediated fratricide effect of NK cells was analyzed using cytotoxicity assay. CD16-overexpressing NK-92 cells were incubated with 25KbPEI with or without endocytosis inhibitor for 12 h at 37°C in a 5% CO2 incubator. Then, NK cells were harvested and incubated with DARA (2 µg/mL) diluted in DPBS for 10 min at 37°C in a 5% CO2 incubator. Target MM.1S cells were labeled with CFSE. Effector and target cells were co-cultured at an E:T ratio of 1:3 for 4 h. After incubation, cells were stained with Zombie Aqua™ Fixable Viability Kit (423101, Biolegend). Fratricide-induced NK cell death was measured using CytoFLEX flow cytometer (Beckman Coulter). Data were collected using FlowJo software (Treestar).

### NK cell therapy with DARA in MM xenograft

To evaluate the combinational therapeutic effect of human primary NK cells and DARA, an MM.1S model was established using NSG mice (female, 5 weeks old). Mice (n=8 per group) were intravenously injected with 5 × 10⁶ MM.1S-luc cells, followed by DPBS or 5 × 10⁶ primary NK cells on days 3, 7, and 10. Concurrently, DARA (150 µg, A2027, Selleckchem, TX, USA) was intraperitoneally injected. Following tumor cell inoculation, mice were randomly allocated to treatment groups. Tumor growth was monitored using Davinch Q (Davinch K, Seoul, Republic of Korea), an ultraphoton *in vivo* analyzer, by an investigator blinded to treatment group allocation.

### Statistical analysis

In scRNA-seq data, group comparisons between two groups were performed using the Wilcoxon rank-sum test unless otherwise specified. Data are presented as mean ± standard error, unless otherwise specified. All experimental data were statistically analyzed using GraphPad Prism version 8.0 (GraphPad Software, CA, USA). Details of the statistical results are provided in Figure legends. Statistical significance is denoted as follows: \**P* < 0.05; \*\**P* < 0.01; \*\*\**P* < 0.001; \*\*\*\**P* < 0.0001; and NS, not significant.

## Acknowledgments

The authors would like to thank the patients and healthy donors for their blood donations. We would like to express our gratitude to prof. Sun-Young Kong for providing the MM.1S and MM.1S_Luc cell line and prof. Yong Wha Moon for supplying the NK-92 CD16OE, which were crucial for the experiments conducted in this study.

## Author Contributions

K-S P and S-H C designed the research; S-H C, H P, E-S K and S-Y R performed experiments; M L and S-H C performed in silico analysis of patient-derived datasets; S C, E M and K-S R analyzed data; I K and S-Y R provided primary material and critically discussed the results; K-S P and S-H C wrote the manuscript; K-S P and S-H C supervised the project and reviewed and edited the manuscript.

## References

1. Lonial, S. et al. Daratumumab monotherapy in patients with treatment-refractory multiple myeloma (SIRIUS): an open-label, randomised, phase 2 trial. Lancet 387, 1551–1560 (2016).

2. Sonneveld, P. et al. Overall Survival With Daratumumab, Bortezomib, and Dexamethasone in Previously Treated Multiple Myeloma (CASTOR): A Randomized, Open-Label, Phase III Trial. J Clin Oncol 41, 1600–1609 (2023).

3. Sanchez, L., Wang, Y., Siegel, D.S. & Wang, M.L. Daratumumab: a first-in-class CD38 monoclonal antibody for the treatment of multiple myeloma. J Hematol Oncol 9, 51 (2016).

4. Wang, Y. et al. Fratricide of NK Cells in Daratumumab Therapy for Multiple Myeloma Overcome by Ex Vivo-Expanded Autologous NK Cells. Clin Cancer Res 24, 4006–4017 (2018).

5. Maura, F. et al. Genomic and immune signatures predict clinical outcome in newly diagnosed multiple myeloma treated with immunotherapy regimens. Nat Cancer 4, 1660–1674 (2023).

6. Gars, M.L. et al. CD38 contributes to human natural killer cell responses through a role in immune synapse formation. bioRxiv, 349084 (2019).

7. Rah, S.Y., Kwak, J.Y., Chung, Y.J. & Kim, U.H. ADP-ribose/TRPM2-mediated Ca2+ signaling is essential for cytolytic degranulation and antitumor activity of natural killer cells. Sci Rep 5, 9482 (2015).

8. Mallone, R. et al. Signaling through CD38 induces NK cell activation. Int Immunol 13, 397–409 (2001).

9. Viola, D. et al. Daratumumab induces mechanisms of immune activation through CD38+ NK cell targeting. Leukemia 35, 189–200 (2021).

10. Naeimi Kararoudi, M., et al. CD38 deletion of human primary NK cells eliminates daratumumab-induced fratricide and boosts their effector activity. Blood 136, 2416–2427 (2020).

11. Zocchi, E. et al. Ligand-induced internalization of CD38 results in intracellular Ca2+ mobilization: role of NAD+ transport across cell membranes. FASEB J 13, 273–283 (1999).

12. Fang, C. et al. CD38 produces nicotinic acid adenosine dinucleotide phosphate in the lysosome. J Biol Chem 293, 8151–8160 (2018).

13. Choi, S.H. et al. Chemical priming of natural killer cells with branched polyethylenimine for cancer immunotherapy. J Immunother Cancer 10 (2022).

14. Berthelier, V., Tixier, J.M., Muller-Steffner, H., Schuber, F. & Deterre, P. Human CD38 is an authentic NAD(P)+ glycohydrolase. Biochem J 330 (Pt 3), 1383–1390 (1998).

15. Perraud, A.L. et al. ADP-ribose gating of the calcium-permeable LTRPC2 channel revealed by Nudix motif homology. Nature 411, 595–599 (2001).

16. Wang, L.H., Rothberg, K.G. & Anderson, R.G. Mis-assembly of clathrin lattices on endosomes reveals a regulatory switch for coated pit formation. J Cell Biol 123, 1107–1117 (1993).

17. Jones, A.T. & Clague, M.J. Phosphatidylinositol 3-kinase activity is required for early endosome fusion. Biochem J 311 (Pt 1), 31–34 (1995).

18. Glaria, E. & Valledor, A.F. Roles of CD38 in the Immune Response to Infection. Cells 9 (2020).

19. Kar, A., Mehrotra, S. & Chatterjee, S. CD38: T Cell Immuno-Metabolic Modulator. Cells 9 (2020).

20. Wang, Z.J. et al. Xestospongin C, a Reversible IP3 Receptor Antagonist, Alleviates the Cognitive and Pathological Impairments in APP/PS1 Mice of Alzheimer’s Disease. J Alzheimers Dis 72, 1217–1231 (2019).

21. Lange, I. et al. TRPM2 functions as a lysosomal Ca2+-release channel in beta cells. Sci Signal 2, ra23 (2009).

22. Kraft, R., Grimm, C., Frenzel, H. & Harteneck, C. Inhibition of TRPM2 cation channels by N-(p-amylcinnamoyl)anthranilic acid. Br J Pharmacol 148, 264–273 (2006).

23. Togashi, K., Inada, H. & Tominaga, M. Inhibition of the transient receptor potential cation channel TRPM2 by 2-aminoethoxydiphenyl borate (2-APB). Br J Pharmacol 153, 1324–1330 (2008).

24. Nabar, N.R. et al. LRRK2 is required for CD38-mediated NAADP-Ca(2+) signaling and the downstream activation of TFEB (transcription factor EB) in immune cells. Autophagy 18, 204–222 (2022).

25. Zurli, V. et al. Phosphoproteomics of CD2 signaling reveals AMPK-dependent regulation of lytic granule polarization in cytotoxic T cells. Sci Signal 13 (2020).

26. Hsu, H.T. et al. NK cells converge lytic granules to promote cytotoxicity and prevent bystander killing. J Cell Biol 215, 875–889 (2016).

27. Hsu, H.T. & Orange, J.S. Distinct integrin-dependent signals define requirements for lytic granule convergence and polarization in natural killer cells. Sci Signal 7, pe24 (2014).

28. Krzewski, K. & Coligan, J.E. Human NK cell lytic granules and regulation of their exocytosis. Front Immunol 3, 335 (2012).

29. Tong, L., Lee, S. & Denu, J.M. Hydrolase regulates NAD+ metabolites and modulates cellular redox. J Biol Chem 284, 11256–11266 (2009).

