## Supplementary information for "CD38 redistribution protects natural killer cell from daratumumab-induced fratricide while enhancing anti-myeloma activity"

Running title: CD38 redistribution enhances NK cell immunotherapy


Seung Hee Choi[1, 4†*], Hail Park[1†], Ki Seo Ryu[1], Minwook Lee[5], Eunchong Maeng[1], Eun-Su Ko[1], Seohyun Cho[1], Isaac Kim[2], So-Young Rah[3], Kyung-Soon Park[1*]

[1] Division of life science, Department of Biomedical Science, CHA University, Seongnam-si, Korea (the Republic of)

[2] Department of Surgery, Bundang CHA Medical Center, CHA University, Seongnam-si, Korea (the Republic of)

[3] Department of Biochemistry and Molecular Biology, Jeonbuk National University Medical School, Jeonju-si, Korea (the Republic of)

[4] Northwestern Medicine Malnati Brain Tumor Institute of the Lurie Comprehensive Cancer Center, Feinberg School of Medicine, Northwestern University, Chicago, Illinois, USA.

[5] Department of Life Science, College of Natural Sciences, Hanyang University, Wangsimni-ro 222, Seongdong-gu, Seoul 04763, Republic of Korea.

[†] These authors contributed equally to this work.

***Corresponding authors**

Professor Kyung-Soon Park (kspark@cha.ac.kr)

Seung Hee Choi, Ph.D. (choicat14@gmail.com)


**The file includes**:

Supplementary Materials and Methods

Supplementary Figure 1 to 6

### Supplementary Materials and Methods

#### Quantification of CD38 internalization

Quantitative analysis of CD38 internalization was performed using Fiji (ImageJ, NIH, Bethesda, MD, USA) on confocal images of C_NK and Chem_NK cells with or without pretreatment with the endocytosis inhibitors WM or CPZ. For each cell, membrane-rim and cytoplasmic masks were generated by intensity thresholding and erosion of the whole-cell region of interest (ROI) to define the surface and intracellular CD38 regions, respectively. Background-corrected fluorescence intensities were measured within each ROI, and the intracellular-to-surface CD38 fluorescence ratiowas calculated for each cell.

#### Flow cytometry analysis

Flow cytometry analysis was performed as described in the Materials and Methods section of the main manuscript.

#### Cytotoxicity assay

Cytotoxicity assay was performed as described in the Materials and Methods section of the main manuscript.

#### Bioinformatic analysis of scRNA-seq data from patients treated with DKRd therapy

Single-cell RNA sequencing (scRNA-seq) data generated from patients enrolled in the phase II NCT03290950 trial were analyzed after authorized access. This study evaluated daratumumab, carfilzomib, lenalidomide, and dexamethasone (DKRd) therapy in newly diagnosed multiple myeloma. The dataset was obtained from the European Genome-phenome Archive under accession number EGAD00001011132, corresponding to the study by Maura et al [29]. Bone marrow samples were collected before treatment initiation (T1) and after completion of eight cycles of therapy (T2). Clinical annotations, including minimal residual disease (MRD) status and progression-free survival, were retrieved from the accompanying supplementary clinical table.

#### scRNA-seq preprocessing, integration, and cell type annotation

Filtered gene-barcode matrices were imported into Seurat version 5.0.3. Mitochondrial transcript content was calculated using mitochondrial genes defined from the hg38 GTF annotation rather than conventional gene-name pattern matching. Cells were filtered according to the number of detected genes and mitochondrial transcript proportion using batch-specific thresholds determined after inspection of quality-control distributions, as suggested by Seurat vignette. Data integration and clustering were performed using SCTransform with the glmGamPoi method while regressing out mitochondrial transcript content, followed by principal component analysis, Harmony-based batch correction, graph-based clustering, and UMAP visualization. For downstream expression-based analyses, normalized RNA expression values from the RNA assay were used. Cell type annotation was performed using SingleR version 2.4.1 with HumanPrimaryCellAtlasData() as the reference, and NK-cell populations were extracted for downstream analyses.

#### NK-cell-focused downstream analyses

NK-cell abundance was quantified at the patient level as the proportion of NK cells among all profiled cells from each sample. CD38 expression in NK cells was calculated from normalized RNA expression values and summarized as the mean normalized expression across NK cells for each patient. For CD38-stratified analyses, NK cells were classified as $CD38^{+}$ when normalized CD38 expression was greater than 0 and as $CD38^{-}$ otherwise. Gene-set activity scores were calculated using predefined marker sets. Patient-level correlations were evaluated between mean NK-cell CD38 expression and module scores, and MRD-stratified comparisons were performed at either the patient or group level, as appropriate.

#### Intracellular calcium measurement

Intracellular calcium measurement was performed as described in the Materials and Methods section of the main manuscript.

### Supplementary Figure

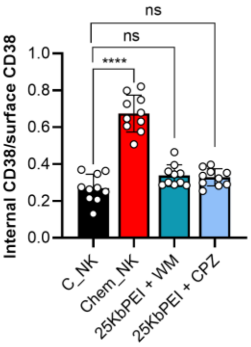


**Supplementary Figure 1. Quantification of intracellular CD38 redistribution following chemical priming and endocytosis inhibitor treatment.**

Quantification of the intracellular-to-surface CD38 fluorescence intensity ratio in control NK cells (C_NK) and chemically primed NK cells (Chem_NK), following pre-incubation with or without WM (200 nM) or CPZ (15 μM) for 1 h. Measurements were obtained from confocal images corresponding to Fig. 1D. Individual data points represent analyzed cells. Chem_NK cells were generated by treatment with 25KbPEI (5 μg/mL) for 12 h. Statistical analyses were performed using an ordinary one-way ANOVA with Tukey’s multiple comparisons test. Data are presented as mean ± SD. ns, not significant; $****P < 0.0001$.

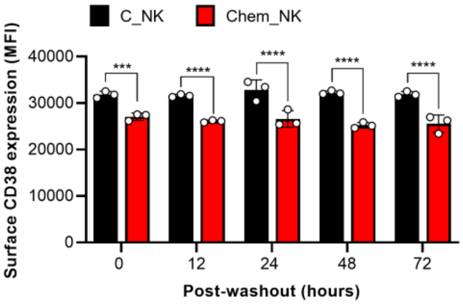


**Supplementary Figure 2. Sustained reduction of surface CD38 expression following chemical priming.**

Surface CD38 expression in C_NK and Chem_NK cells at the indicated times (0–72 h) following removal of 25KbPEI. Surface CD38 expression was measured by flow cytometry and is presented as mean fluorescence intensity (MFI). Each experiment was conducted at least three times. Statistical analyses were performed using a two-way ANOVA with Šídák’s multiple comparisons test. Data are presented as mean ± SD. ***$P < 0.001$; ****$P < 0.0001$.

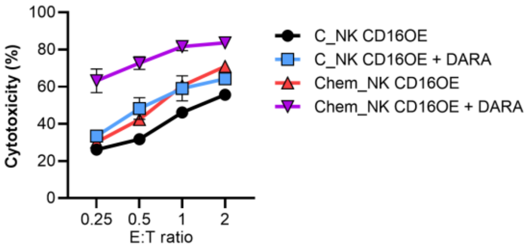


**Supplementary Figure 3. Enhanced cytotoxicity against MM.1S cells by the combination of chemically primed CD16-overexpressing NK cells and DARA *in vitro*.**

Cytotoxicity of control and chemically primed CD16-overexpressing NK-92 (C_NK CD16OE and Chem_NK CD16OE) cells in the presence or absence of DARA (20 µg/mL) was measured using a CFSE/7-AAD assay. Effector cells were cocultured with target cells (MM.1S) at the indicated E:T ratios for 2 h. Chem_NK-CD16OE cells were generated by treatment with 25KbPEI (5 µg/mL) for 12 h. Each experiment was conducted at least three times. Data are presented as mean ± SD.

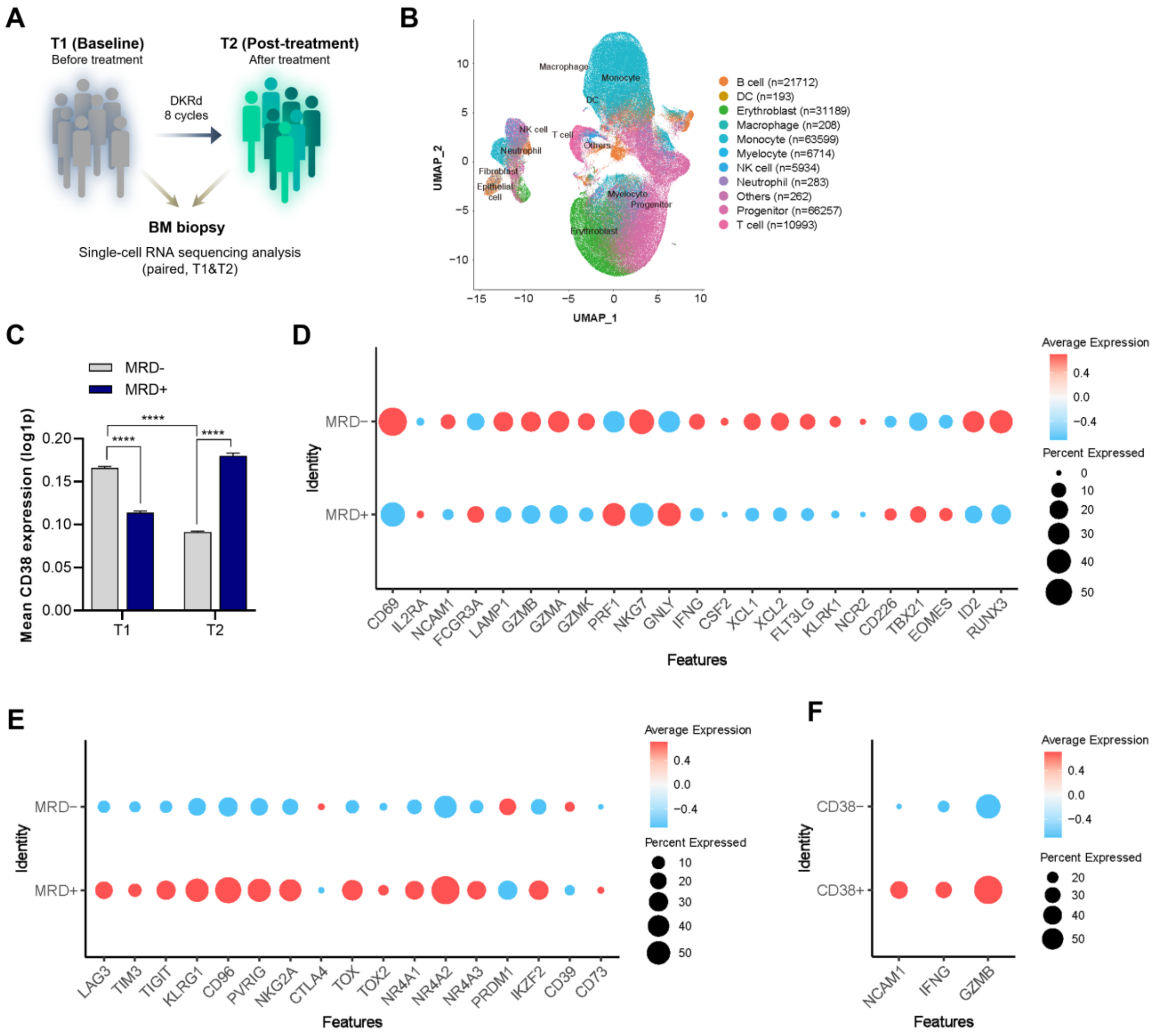


**Supplementary Figure 4. Clinical single-cell transcriptomic analysis of CD38-expressing NK cells during DARA-containing therapy.**

(**A**) Schematic illustration of the clinical study evaluating DARA-containing DKRd therapy in patients with multiple myeloma (NCT03290950). Bone marrow samples were collected before treatment (T1) and after eight cycles of treatment (T2) for paired single-cell RNA sequencing analysis. (**B**) Uniform manifold approximation and projection (UMAP) of annotated immune cell populations. Cell populations containing fewer than 50 cells were classified as “Others.” (**C**) CD38 expression in NK cells stratified by treatment response and sampling time point. (**D**) Comparison of NK cell effector phenotype markers in NK cells from patients with measurable residual disease (MRD)-positive and

MRD-negative status after treatment. (**E**) Comparison of NK cell exhaustion marker expression in NK cells from $MRD^{+}$ and $MRD^{-}$ patients. (**F**) Comparison of NK cell-associated genes (NCAM1, IFNG, and GZMB) expression between $CD38^{-}$ and $CD38^{+}$ NK cell populations. Dot size represents the percentage of cells expressing each gene, and color indicates scaled average expression. Statistical analyses were performed using a two-way ANOVA with Tukey’s multiple comparisons test for (C). Details of the statistical analyses performed in R are provided in the Supplementary Materials and Methods.$****P < 0.0001$.

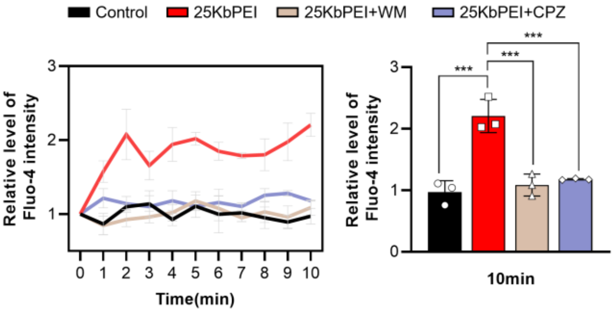



**Supplementary Figure 5. Endocytosis-associated inhibitors attenuate 25KbPEI-induced intracellular $Ca^{2+}$ responses.**

Intracellular $Ca^{2+}$ responses in NK-92MI cells following 25KbPEI (5 μg/mL) stimulation in the presence or absence of WM (200 nM) or CPZ (15 μM). Fluo-4 AM fluorescence was monitored by flow cytometry, and fluorescence intensity at 10 min was quantified. Each experiment was conducted at least three times. Statistical analyses were performed using an ordinary one-way ANOVA with Tukey’s multiple comparisons test. Data are presented as mean ± SEM. . ***$P < 0.001$.

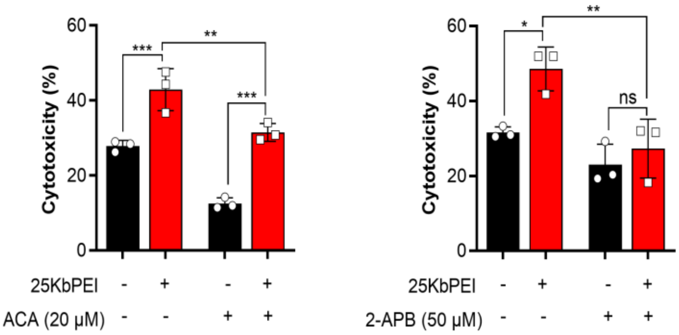


**Supplementary Figure 6. Pharmacological inhibition of TRPM2-associated $Ca^{2+}$ signaling attenuates chemical priming-induced NK cell cytotoxicity.**

Cytotoxicity of NK-92MI cells following chemical priming in the presence or absence of ACA or 2-APB was measured using a CFSE/7-AAD assay. Effector cells were cocultured with target cells (MDA-MB-231) at an E:T ratio 10:1 for 4 h. Each experiment was conducted at least three times. Statistical analyses were performed using a two-way ANOVA with Šídák’s multiple comparisons test. Data are presented as mean ±SD. ns, not significant; *$P < 0.05$; **$P < 0.01$; ***$P < 0.001$.
